# PixiGEMs – From metagenomic reads to genome scale metabolic models

**DOI:** 10.64898/2026.12.07.771989

**Authors:** Yami Ommar Arizmendi Cardenas, Rachel L Theriault, Daniel Fry, Irina Utkina, Billy Law, John Parkinson

**Affiliations:** Program of Molecular Medicine, Hospital for Sick Children, Toronto, Ontario, Canada; Department of Molecular Genetics, University of Toronto, Toronto, Ontario, Canada; Department of Biochemistry, University of Toronto, Toronto, Ontario, Canada; Centre for Global Child Health, Hospital for Sick Children, Toronto, Ontario, Canada

**Keywords:** Metagenomics, Genome scale metabolic models, pixi, Pipeline

## Abstract

We present PixiGEMs (https://github.com/ParkinsonLab/PixiGEMs), a pipeline for the generation of genome scale metabolic models from metagenomic sequence data for use in constraints-based modelling. Starting with raw sequence data, PixiGEMs automates quality and host filtering, contig assembly, binning, taxonomic and functional annotation, enzyme prediction and generation of simulation-ready models. Through the adoption of the pixi package management tool, PixiGEMs offers seamless, cross-platform compatibility. By re-analysing publicly available metagenomic samples, we demonstrate PixiGEMs fast running times and its ability to generate genome-scale metabolic models (GEMs), even from uncommon bacterial species in western populations. PixiGEMs metabolic models have an increased number of enzymes compared to models from previous pipelines. Moreover, this enzyme content resembles the one found in manually curated models.

**Availability and implementation:** ParkinsonLab/PixiGEMs (https://github.com/ParkinsonLab/PixiGEMs)

## 1. INTRODUCTION

Traditionally, studies of complex microbial communities have focused on taxonomic composition, yielding limited functional insights. With increasing interest in uncovering causal relationships, attention has shifted to dissecting the interactions that help support community dynamics. At the forefront of these investigations are genome-scale metabolic models (GEMs), mathematical representations of the metabolic capacity of an organism. GEMs can be used in constraints-based simulation environments such as MICOM (Diener, Gibbons, and Resendis-Antonio 2020) and BacArena (Bauer *et al*. 2017) to model the metabolic interactions between taxa (Josephs-Spaulding *et al*. 2025, Utkina *et al*. 2025).

The creation of GEMs is computationally complex and laborious. To avoid model reconstruction, it is possible to rely on GEMs stored in repositories such as APOLLO (Heinken *et al*. 2025) or BiGG (King *et al*. 2016), but repositories may not include taxa present in the sample of interest (e.g., APOLLO’s catalogue only includes bacterial species found in humans which may not reflect those found in other hosts or environmental samples). Furthermore, repository models may not capture strain-level differences reflected by taxa in samples of interest, particularly for populations or environments that are underrepresented in public repositories. This highlights the need for a pipeline capable of automating the generation of GEMs from raw metagenomic data.

While several pipelines have been developed to process metagenomic sequence data to generate metagenomic-assembled genomes (MAGs), only a handful are capable of generating GEMs (Yepes-GarcÍa and Falquet 2026), namely metaGEM (Zorrilla *et al*. 2021), StrainMake (Hennecart *et al*. 2026), Metagenomics-toolkit (Belmann *et al*. 2025) and KBase (Chivian *et al*. 2023). All except KBase, which is web-based, are command-line pipelines that are run on a local server. Although KBase does not require installation, it cannot be readily scaled or applied to sensitive data. Remaining pipelines require the installation of every tool used (**Supplementary Table 1**) often facilitated by conda environments or docker containers. Due to conflicting software dependencies between tools, multiple containers or environments are needed. For example, metaGEM uses a conda environment exclusively for the binning tool MetaWRAP (Uritskiy, DiRuggiero, and Taylor 2018) since its requirement for Python 2 is incompatible with other software in the pipeline requiring Python 3. Pipelines such as StrainMake and Metagenomics-toolkit install each required tool within its own single conda environment or docker container, respectively, leading to inflated installation sizes. For example, while metaGEM relies on two conda environments requiring a total of 3.1 GB of space, the 36 conda environments associated with StrainMake together require 26 GB of space (see **Supplementary Table 2**). Despite the usage of environments, version conflicts often occur during installation. To further complicate pipeline usage, they differ in required compute cluster architecture. Metagenomics-toolkit is designed to run in cloud computing clusters while StrainMake and metaGEM were designed for high-performance clusters (HPCs), with the caveat that StrainMake requires HPC nodes with runtime access to the internet.

Here we present PixiGEMs, an automated pipeline for processing raw metagenomic sequence data and GEM reconstruction that handles dependency conflicts and enables multiple deployment options. For software installation, PixiGEMs relies on the package management tool pixi (Fischer *et al*. 2025). Pixi offers significant advantages over other package management tools like conda, most notably by rapidly solving package dependencies for faster installation. In addition, PixiGEMs can install all required tools in a single workspace, avoiding the use of multiple conda environments or docker containers. PixiGEMs resolves this issue through allowing the creation of separate environments within the same workspace, resulting in an installation size of 12 GB, a value between StrainMake and metaGEM (**Supplementary Table 2**). One-time workspace installation requires internet connection with detailed documentation provided. Once installed PixiGEMs can be run offline making it compatible with computing nodes of HPCs or local servers. A further advantage of pixi is the use of lock files and toml files supporting reproducibility and transparency of software versions, enabling tools to be updated or added to the pipeline, a complicated task for docker containers. By keeping track of tools needed in the toml files, and by facilitating its modification, pixi tackles the problem of “software drift”, where software becomes unusable because of updates on its dependencies. PixiGEMs relies on the workflow manager Snakemake (Köster and Rahmann 2012) to run every tool in each step of the metagenomic processing. Snakemake allows PixiGEMs to take full advantage of HPCs, by running multiple jobs in parallel whenever possible.

## 2. IMPLEMENTATION

PixiGEMs is split into five main stages: pre-processing, binning, taxonomic classification, GEM reconstruction, and genome annotation (**Fig. 1**). In the pre-processing stage, raw reads are cleaned and filtered with BBDuk (Bushnell 2014). Next, host filtering is performed using bowtie2 (Langmead and Salzberg 2012) and unmapped reads, including singletons passing quality and host filters, are assembled into contigs using MEGAHIT (Li *et al*. 2015).

**Figure 1.**
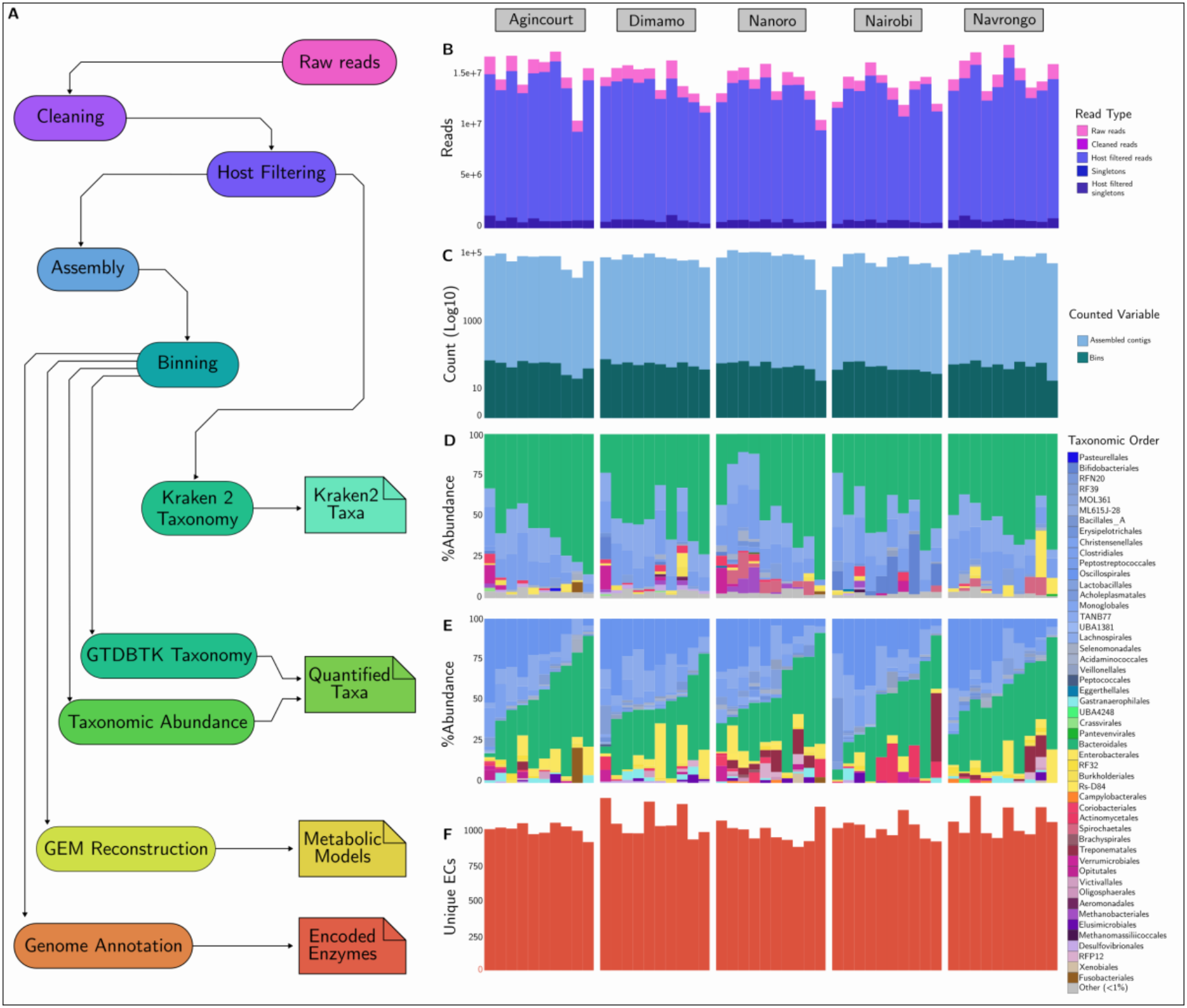
Simplified PixiGEMs pipeline schematic (A) with results using a subset of samples from (*Maghini et al*. 2025) including preprocessing (B), assembly and binning (C), taxonomic classification with Kraken 2 (D) and GTDB-tk (E), as well as the number of unique enzymes per sample (F) predicted by gapseq.

After assembly, contigs are binned using three complementary tools: CONCOCT (Alneberg *et al*. 2014), MetaBAT2 (Kang *et al*. 2019) and MaxBin2 (Wu, Simmons, and Singer 2016), all are based on k-mer and abundance profiles but apply different algorithms: Gaussian mixture model, k-medoid clustering, and expectation-maximization, respectively. Resulting bins are consolidated using MetaWRAP (Uritskiy, DiRuggiero, and Taylor 2018).

Once MAGs have been generated, PixiGEMs performs taxonomic annotation using two complementary strategies. In the first one, MAGs are annotated with GTDB-tk (Chaumeil *et al*. 2022). In the second strategy, all paired and singleton reads passing pre-processing filtering steps are annotated with Kraken2 (Wood, Lu, and Langmead 2019). This complementary approach provides both a high-level taxonomic overview of the sample (Kraken2), together with greater taxonomic resolution for MAGs prioritised for the generation of GEMs (GTDB-tk). After taxonomic classification with GTDB-tk, the abundance of all MAGs – which are used to inform community compositions in downstream modelling – is estimated with metaWRAP’s metawrap_quant module which relies on Salmon (Patro *et al*. 2017); MAG abundances are reported as transcripts per million (TPM). Identification of ORFs and functional annotation of MAGs is performed using Bakta (Schwengers *et al*. 2021). Resulting ORFs are additionally used to predict enzymes with DeepECtransformer (Kim *et al*. 2023), which can be used to help in the manual refinement of GEMs.

GEMs are constructed from MAGs using gapseq (Zimmermann, Kaleta, and Waschina 2021). First, biochemical pathways and transporters are predicted based on sequence similarity with “gapseq find” and “gapseq find-transport” commands, respectively. Then, reconstruction of a draft network is performed with “gapseq draft”. Based on the resulting draft network and the transport reactions, gapseq then predicts a growth medium with “gapseq medium” which is used to perform gap-filling with “gapseq fill”.

The final output of PixiGEMs includes a collection of MAGs, with their respective genome annotations, taxonomic annotations, predicted enzymes and GEMs. In addition, we provide relative abundances and media requirements for each GEM, facilitating direct incorporation into the community-based metabolic modelling platform, BacArena (Bauer *et al*. 2017).

## 3. RESULTS

To demonstrate the performance of PixiGEMs we processed 50 human faecal samples derived from the AWI-Gen Microbiome Project – a multi-site study sampling 1,803 women from Burkina Faso, Ghana, Kenya, and South Africa (Maghini *et al*. 2025) (see **Supplementary Table 1** for the tools used in the original paper). Each metagenomic sample comprises 10.8-18.5 million reads and took an average of 2.82 hours to process with PixiGEMs on a 192 core AMD EPYC CPU with 768 GB of RAM. Across all 50 samples, we obtained an average of 14 high-quality MAGs (completeness >=90% contamination <=10%). Among the main findings in Maghini *et al*. 2025 was the recovery of 244 *Treponema succinifaciens* MAGs. It is thought that this anaerobic spirochete has been lost in modern urban populations and is largely restricted to populations associated with rural or hunter-gatherer lifestyles (Carter *et al*. 2023). All seven of the *T. succinifaciens* MAGs identified from the 50 samples in the original study were also recovered by PixiGEMs, which further identified an additional MAG. Among the eight GEMs generated from the MAGs, the most complete (completeness 100%, contamination 0.04%) resulted in a metabolic model with 1,113 metabolites, 1,280 reactions, and 387 unique EC numbers.

We next compared the performance of PixiGEMs with other existing pipelines that reconstruct GEMs. As we do not have access to a cloud server, we did not include Metagenomics-toolkit in our benchmarks. Notably, we only could run StrainMake to completion, in metaGEM’s refinement step we found a dependency issue preventing us to run it further.

StrainMake identified 581 unique species across the 50 AWI-Gen samples, while PixiGEMs identified 477 species (**Supplemental Figure 1)**. These differences likely arise from the use of more stringent parameters in the processing of reads and generation of MAGs by PixiGEMs. For example, in the initial cleaning stage PixiGEMs uses a Phred score cutoff of 28 which removes a larger proportion of reads that StrainMake which uses a default Phred score of 15 **(Supplemental Figure 2)**. Similarly, during assembly PixiGEMs selects contigs of length greater than 1,000 base pairs resulting in fewer contigs than StrainMake which defaults to a 500 base pair cutoff **(Supplemental Figure 3)**. Together these differences in parameter selection resulted in fewer MAGs generated for PixiGEMs relative to StrainMake **(Supplemental Figure 4)**. Despite producing fewer bins, PixiGEMs identified over 200 more unique enzymes (as defined by unique enzyme commision (EC) numbers) than StrainMake, reflecting differences in the tools used to generate GEMs (gapseq used by PixiGEMs and CarveMe by StrainMake; **Supplemental Figure 5**).

To assess the quality of the models generated by the two pipelines we focused on models generated for *Treponema spp*. and compared them against curated models for these taxa present in the APOLLO repository. We chose to evaluate GEMs in the *Treponema* genus to assess the ability of both pipelines to identify taxa not common in western populations. Both PixiGEMs and StrainMake identified 4 different *Treponema* species (*T. succinifaciens, T. berlinense, T. peruense* and *T. sp900541945*) and reconstructed their GEMs. As StrainMake performs a dereplication step across MAGs from all samples before GEM reconstruction, the pipeline only generated a single representative GEM for each *Treponema* species. In contrast PixiGEMs generates sample-specific GEMs, resulting in eight *T. succinifaciens* GEMs, two *T. berlinense* GEMs, six *T. peruense* GEMs and seven *T. sp900541945* GEMs.

Among the *Treponema* species identified by PixiGEMs and StrainMake, *T. succinifaciens* and *T. berlinense* have 47 and two manually curated GEMs, respectively, available in the APOLLO repository. Across all *Treponema spp*. GEMs PixiGEMs recovered 327 of the 474 ECs present in APOLLO models, while StrainMake models reported 224 ECs (**Supplemental Figure 6**). To further explore the discrepancy between PixiGEMs models with APOLLO models, we next investigated the ability of DeepECtransformer, a sensitive algorithm for accurate prediction of enzymes included in the PixiGEMs pipeline, to identify additional ECs. As expected, DeepECtransformer identified an additional 41 ECs that overlapped with APOLLO models (**Supplemental Figure 6**). Interestingly, for the two taxa not found in the APOLLO repository (*T. peruense* and *T. sp900541945*), PixiGEMs models contained more than half of the ECs present across all 49 APOLLO models, likely associated with core metabolic activities associated with the genus. At the same time, the PixiGEMs models for these two taxa also included ECs that appear to be accessory or largely absent in *T. succinifaciens* and *T. berlinense* APOLLO models, emphasising the need for pipelines capable of delivering sample-specific GEMs to avoid over reliance on repositories such as APOLLO **(Supplemental Figure 6)**.

Focusing on computational performance, we compared run times between PixiGEMs and StrainMake for a single sample (**Supplementary Table 3**). We ran PixiGEMs in three different ways: 1) with access to multiple nodes in an HPC; 2) in a single computing node without job parallelization (191 threads per rule); 3) and in a single computing node with job parallelization but reduced number of threads per rule (63 threads per rule). When run in a single node, parallelization of jobs reduced the total run time by almost 30% compared to non-parallelized jobs, 63 threads per rule and 191 threads per rule respectively. Access to multiple nodes reduced processing time even further. When comparing processing of the same sample using StrainMake, PixiGEMs had similar running times. Host filtering, assembly, annotation, MAG taxonomic classification and model reconstruction steps were faster with PixGEMs. Bin refinement was faster in Strainmake through its reliance on Binette. Cleaning and abundance steps have similar running times in both pipelines. Regarding the binning step, MaxBin2 (PixiGEMs) ran in half the time it as SemiBin2 (StrainMake); CONCOCT (PixiGEMs) has a similar run time to VAMB (StrainMake); and MetaBAT2 (used by both pipelines), ran at the same speed.

## 4. CONCLUSIONS

PixiGEMs is a metagenomic processing pipeline capable of generating simulation-ready GEMs from raw paired-end metagenomic reads. Combining the package management tool pixi with the process management tool Snakemake, PixiGEMs offers a flexible and scalable pipeline that can be deployed across multiple computational architectures. PixiGEMs offers improved performance over existing pipelines and provides an effective tool to account for strain-specific differences in model reconstructions. PixiGEMs is available at (https://github.com/ParkinsonLab/PixiGEMs).

## DATA AND CODE AVAILABILITY

PixiGEMs is available as open-source software under the MIT license in the GitHub repository *ParkinsonLab/PixiGems* (https://github.com/ParkinsonLab/PixiGEMs).

## ACKNOWLEDGEMENTS

We thank the members of the Parkinson Lab for their invaluable feedback and guidance during the development and testing of this pipeline. This includes, in no particular order: Ana Popovic, Gowshigga Thamotharampillai, James St Pierre, Grant Stevens, Duncan Carruthers-Lay, Ryan Chieu, Grace Parish, and Khairatun Yusuff.

## SUPPLEMENTARY TABLES

**Supplementary Table 1.**
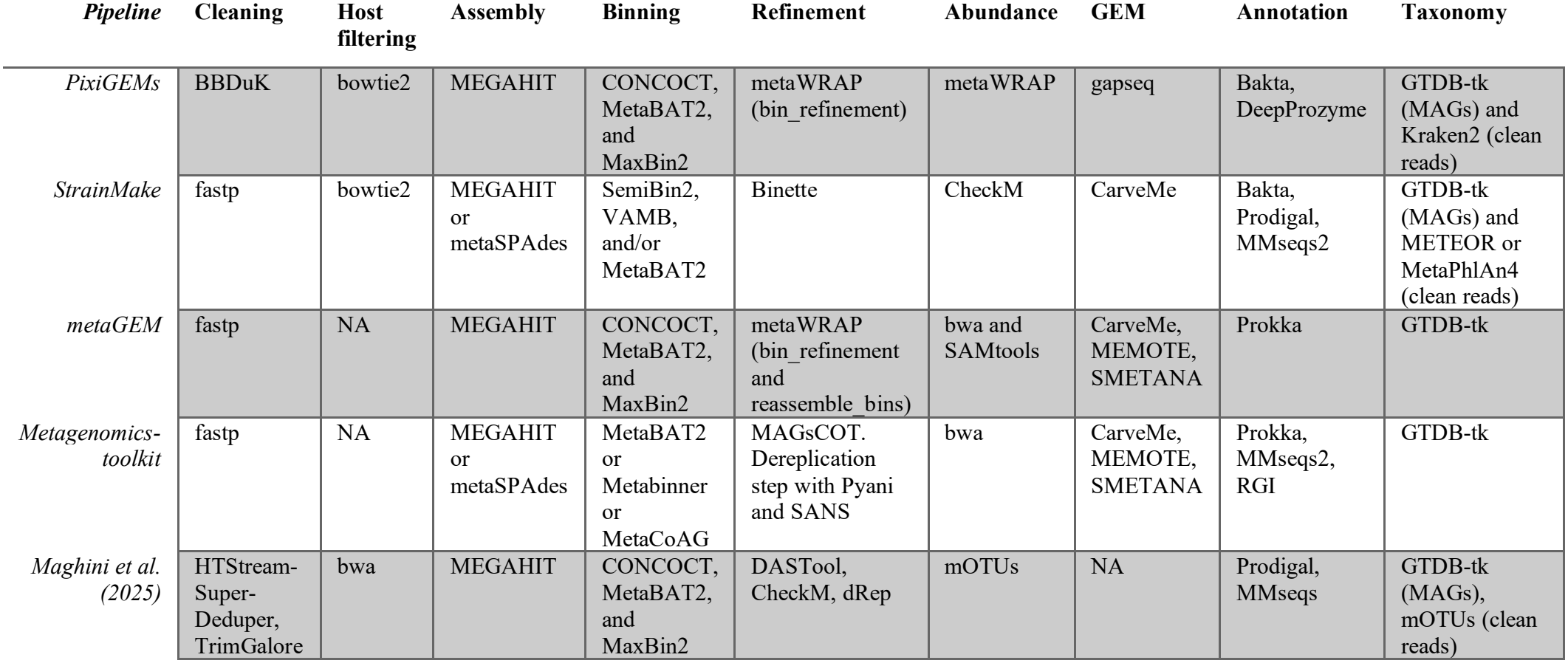
Comparison of tools used by different metagenomic pipelines and the tools used in Maghini et al. (2025). If the step is absent in the pipeline, a NA was added.

**Supplementary Table 2.**
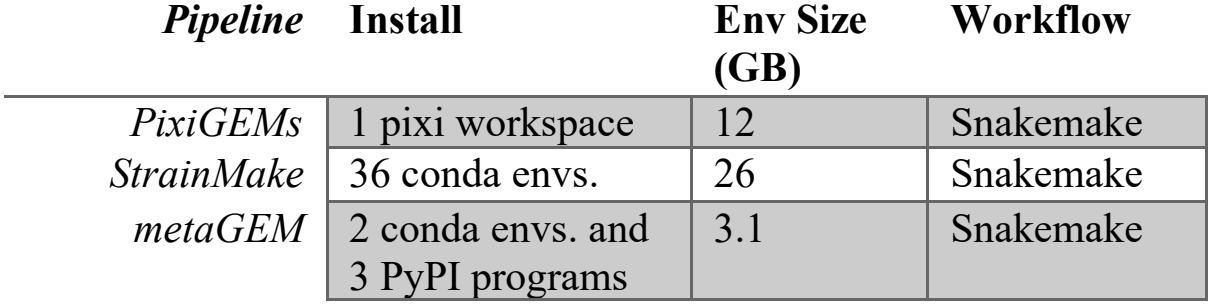
Comparison of metagenomic pipelines capable of GEM reconstruction in terms of tools used for installation, installation size (not considering databases), and tools used to manage the workflow of the different pipelines.

**Supplementary Table 3.**
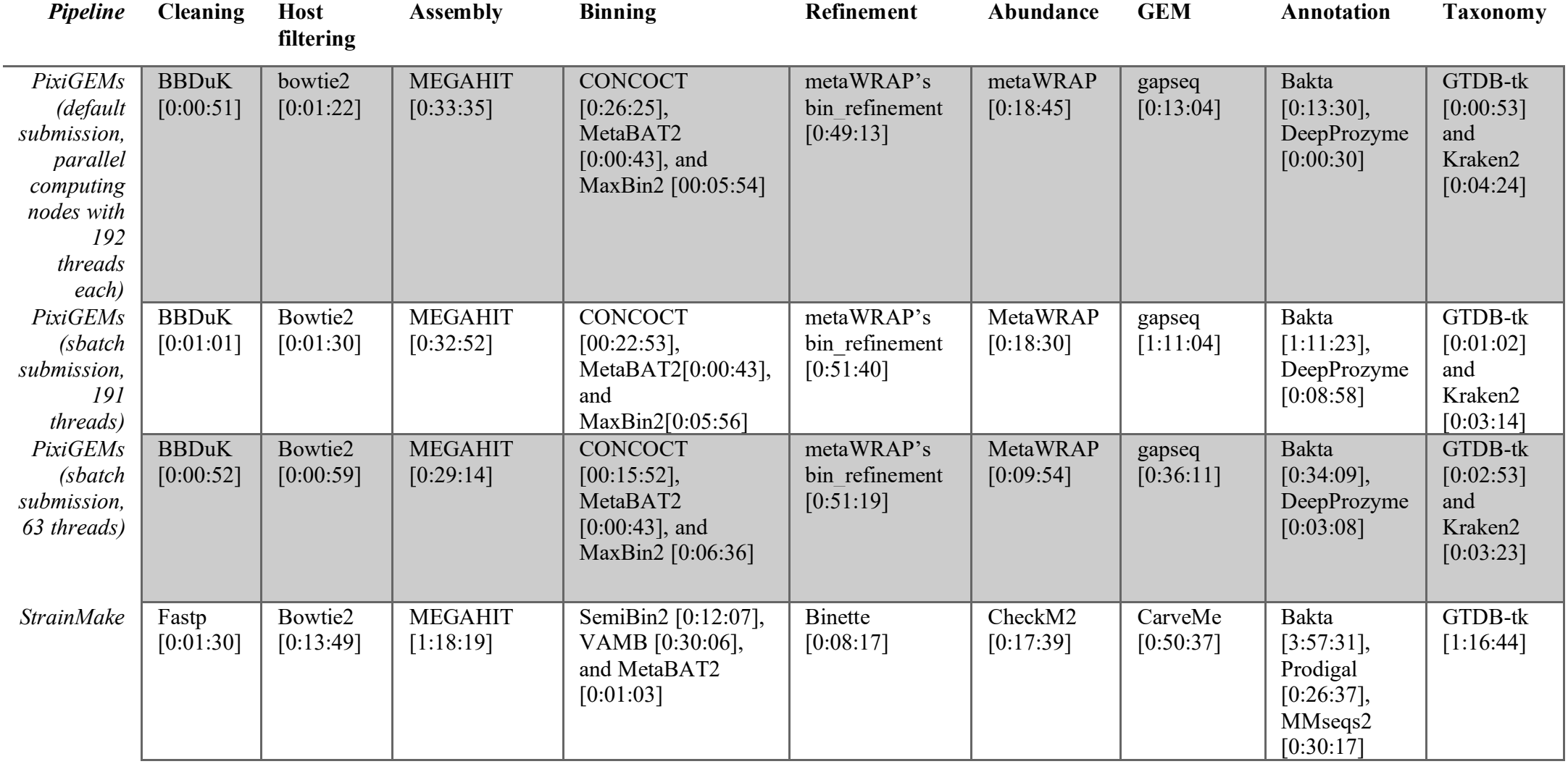
Performance (wall-clock time in hours:minutes:seconds) of the different pipelines for each step. Each column represents a step in the metagenomic processing, while each row represents a metagenomic pipeline. If the step required more than one tool, all tools are listed and comma separated with their respective times indicated. For steps involving MAGs (GEM, and Annotation), the time for the MAG that took the longest time to run is shown. In the Taxonomy step, MAGs were classified with GTDB-tk; while, cleaned reads were classified with Kraken2. The sample with the most reads (SRR31227256) was considered for this benchmark. Three different modes to run PixiGEMs are shown: default submission, in which each step is submitted in parallel to the SLURM queueing system and run individually in a computing node with 192 threads; submitting to a single computing node with sbatch and running all steps with 191 threads (i.e., there is no parallelization); and submitting to a single computing node with sbatch and running all steps with 63 threads (i.e., this allows parallelization of up to 3 jobs, but with reduced number of threads).

**Supplementary Table 4.** Supplementary_table4.xlsx file with all EC numbers used for Supplementary figure 6.

## SUPPLEMENTARY FIGURES

**Supplementary Figure 1.**
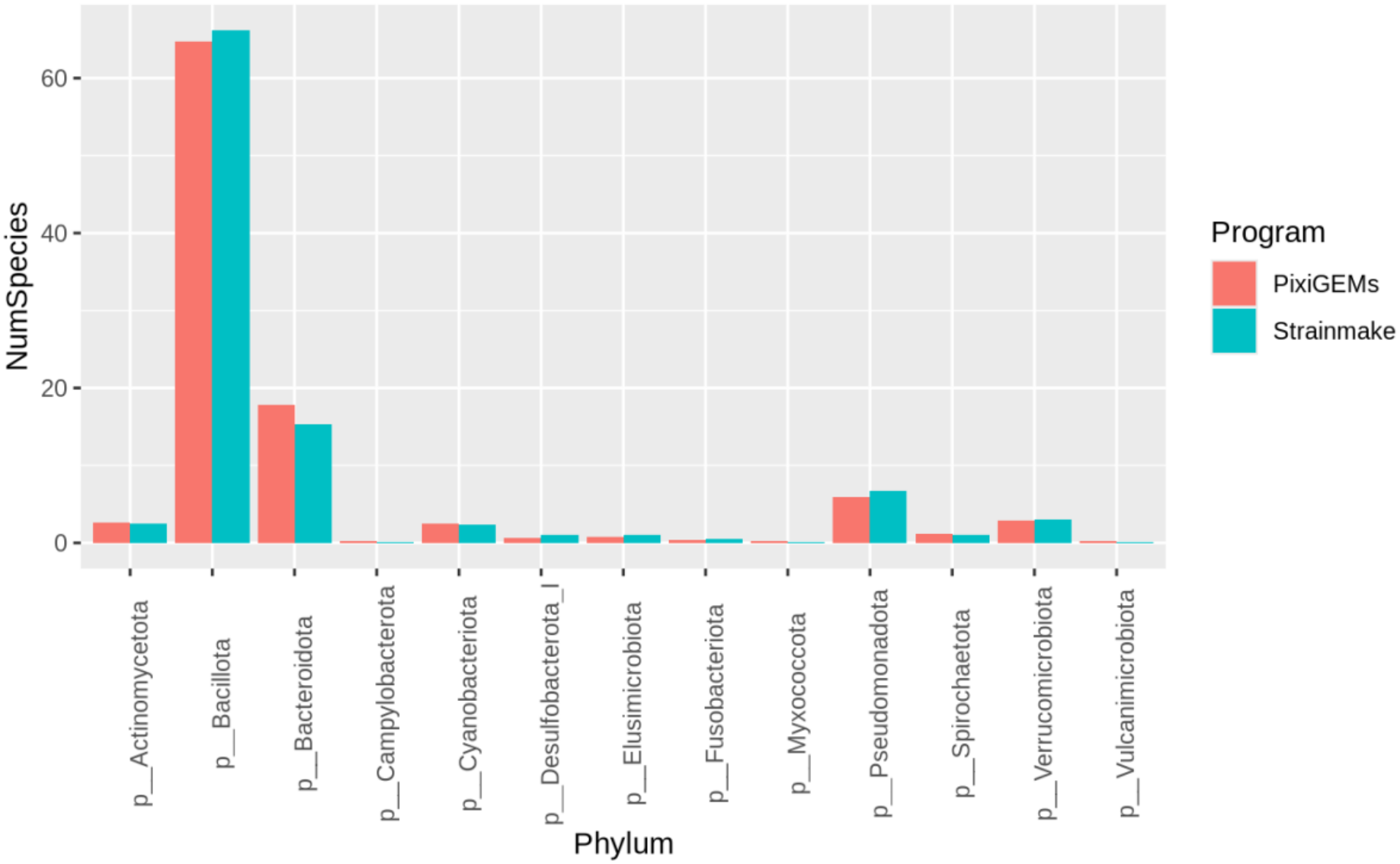
Number of unique taxa across all samples grouped by phyla identified with PixiGEMs and StrainMake.

**Supplementary Figure 2.**
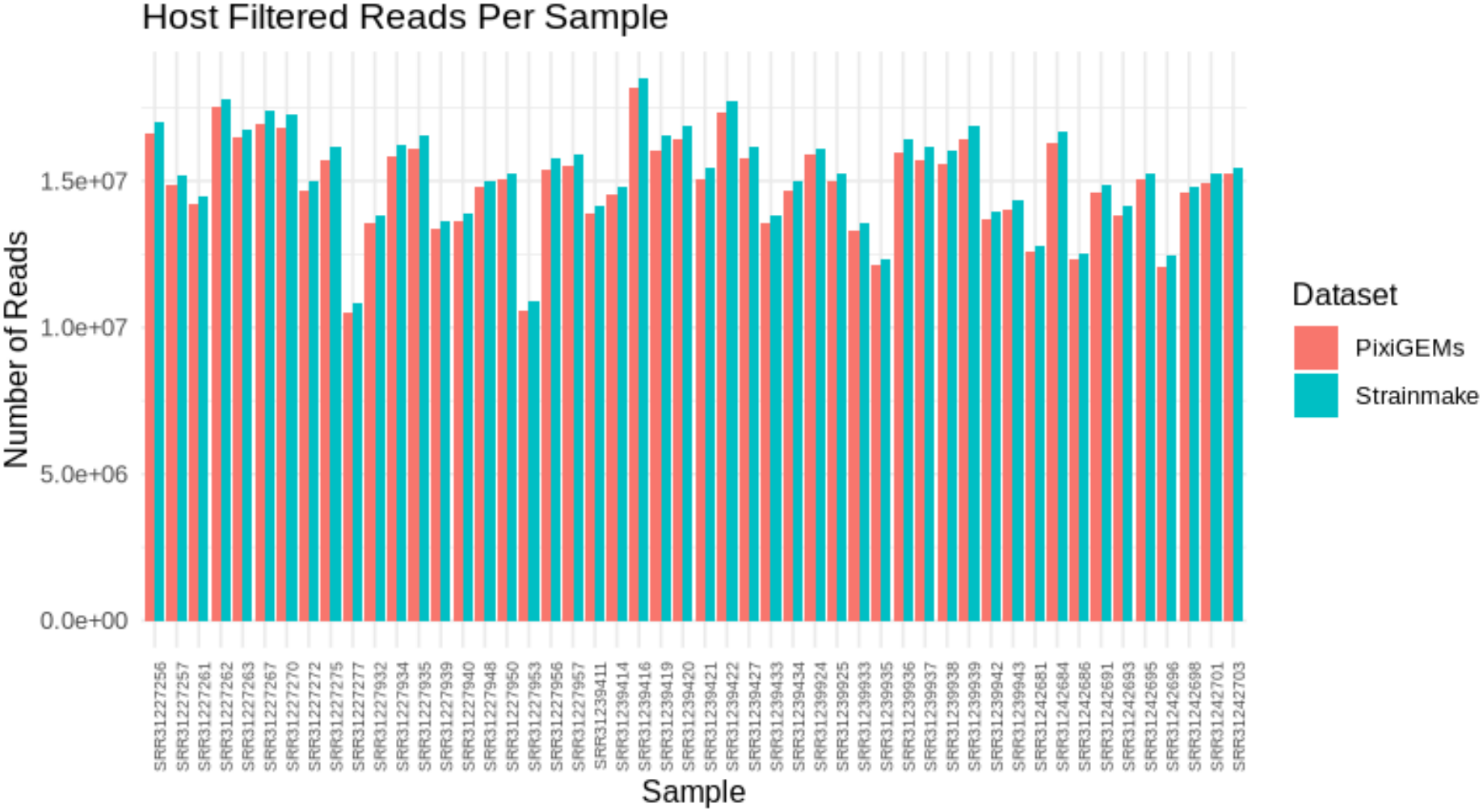
Number of reads left after quality and host filtering for PixiGEMs and StrainMake. BBDuk is used to quality filter reads in PixiGEMs, while StrainMake uses fastp. Both pipelines use bowtie2 to filter host reads.

**Supplementary Figure 3.**
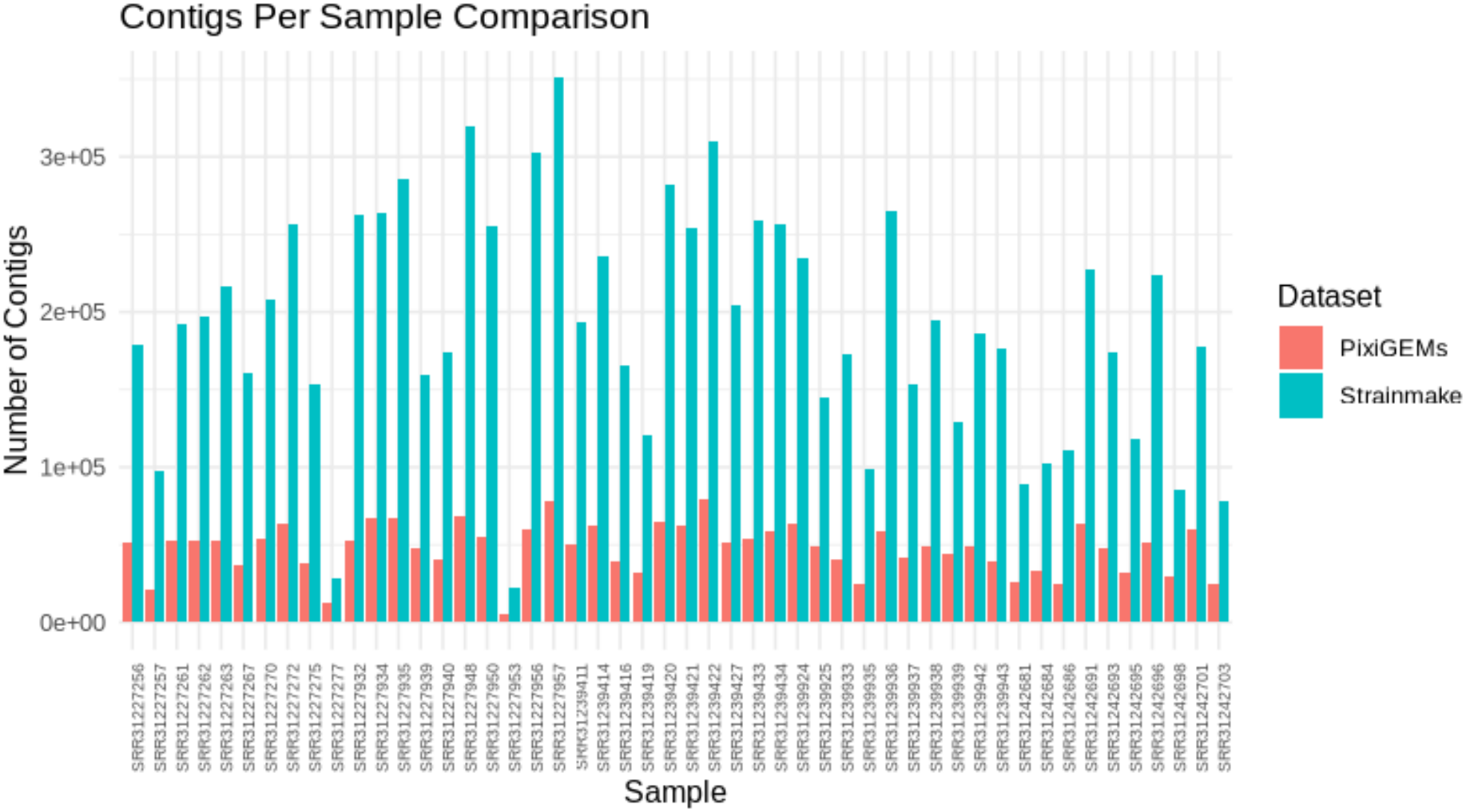
Number of contigs per sample obtained with PixiGEMs and StrainMake after assembly with MEGAHIT. Default contig length used in PixiGEMs is 1,000 bp. StrainMake default contig length is 500 bp.

**Supplementary Figure 4.**
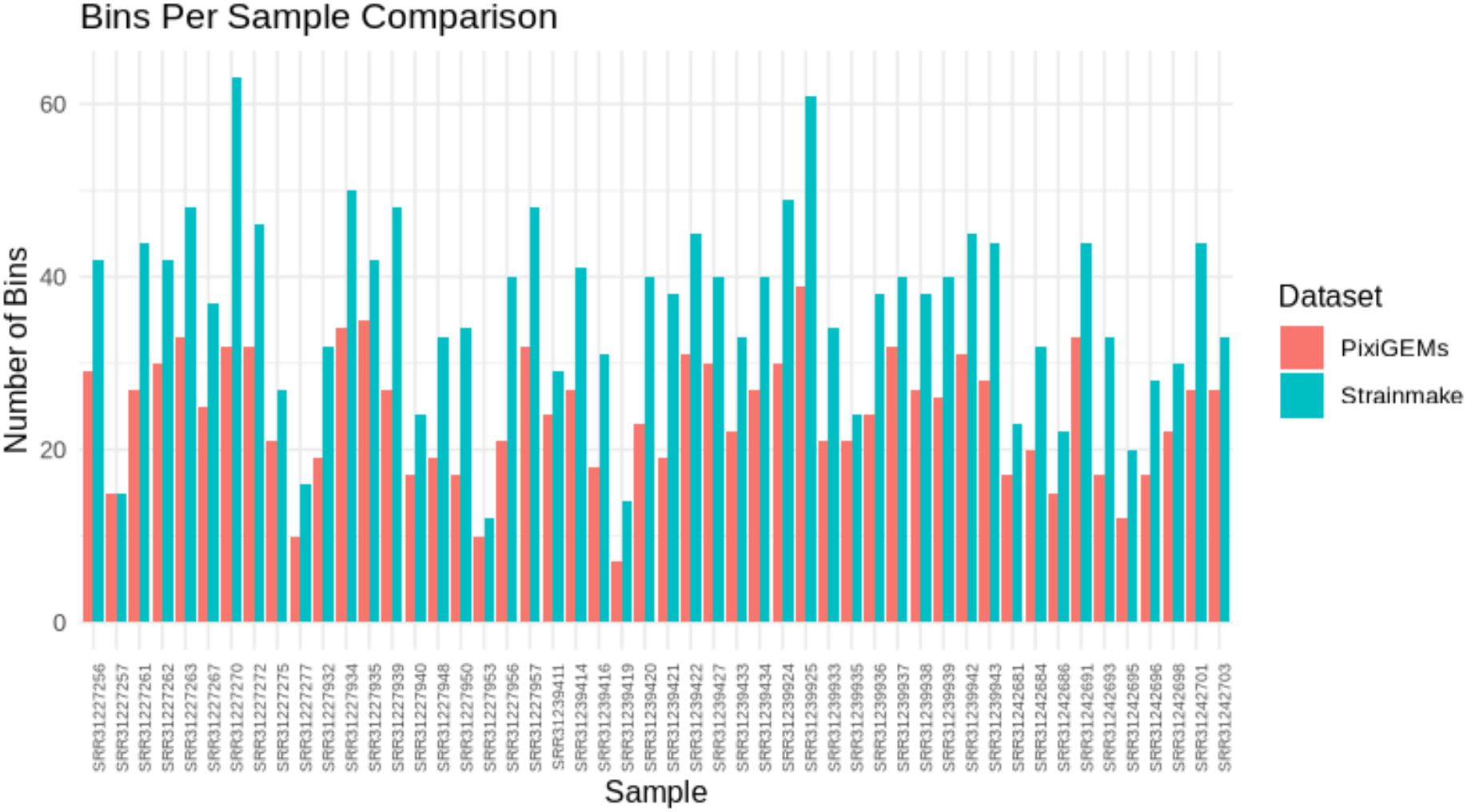
Number of bins obtained per sample with PixiGEMs and StrainMake after bin refinement.

**Supplementary Figure 5.**
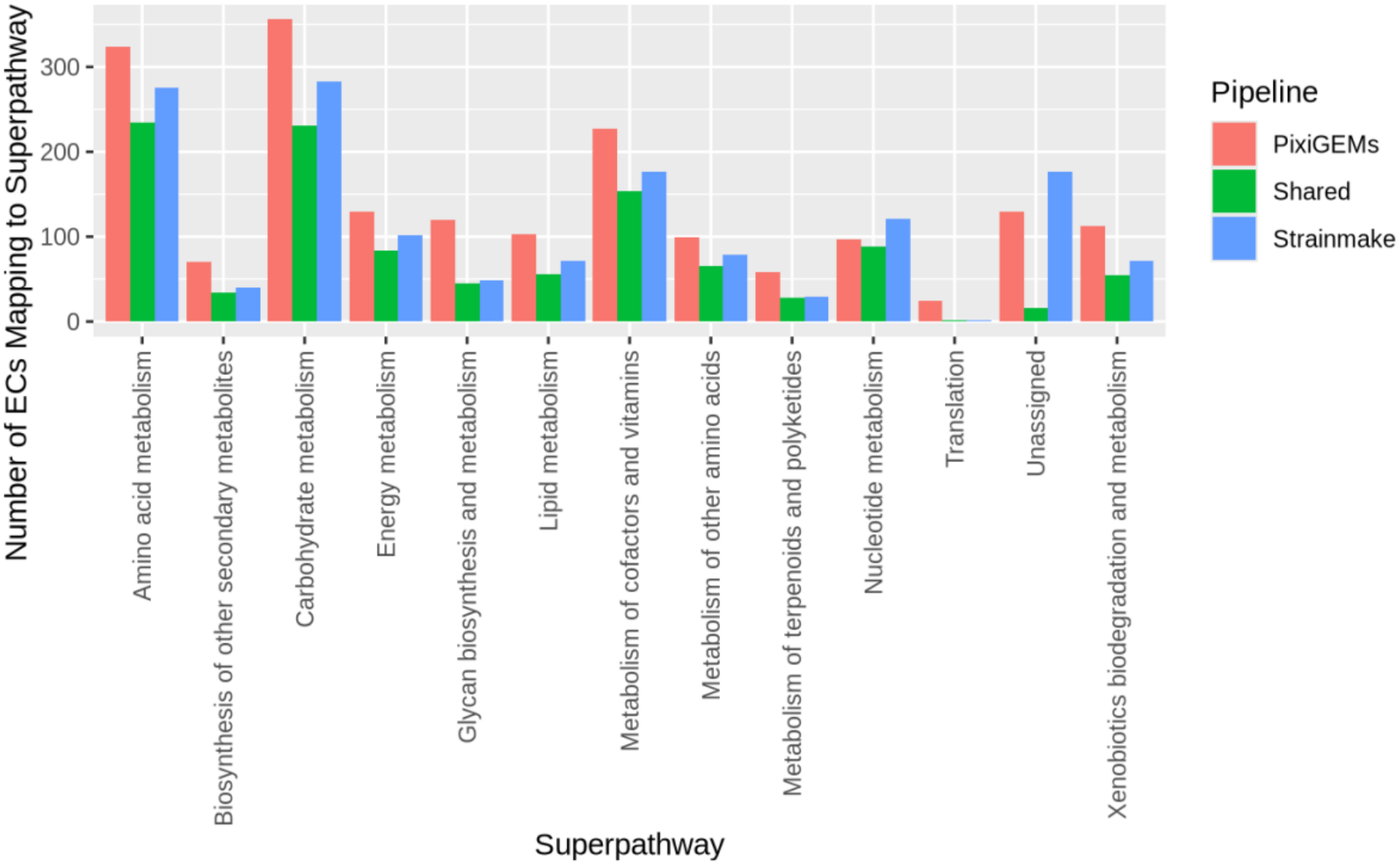
Number of unique EC numbers across all metabolic models obtained with each pipeline and grouped by KEGG’s superpathways. EC numbers found in PixiGEMs using DeepEC are not included.

**Supplementary Figure 6.**
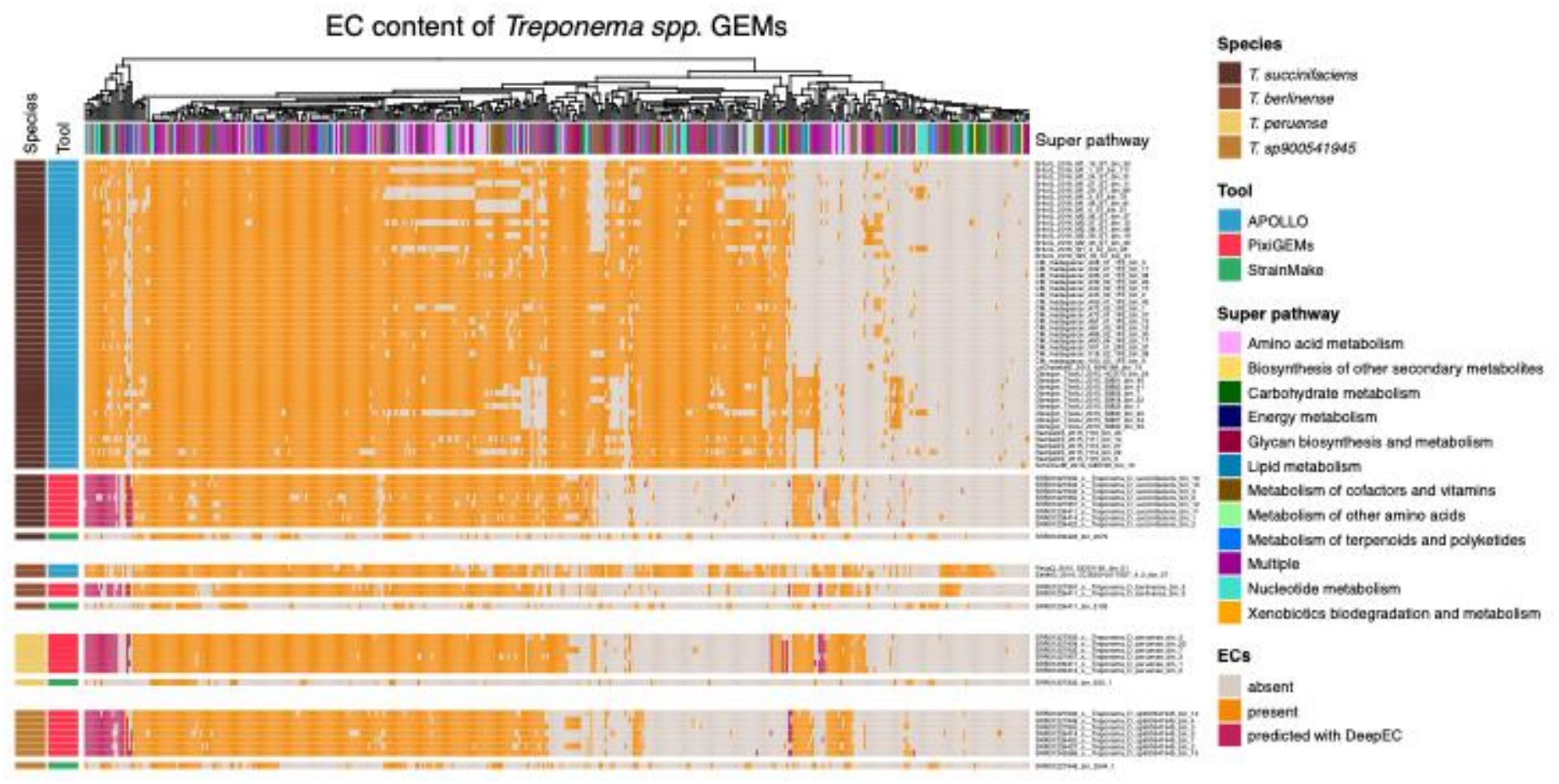
Heatmap of ECs included in *Treponema spp*. APOLLO, PixiGEMs and StrainMake GEMs. To retrieve EC numbers from APOLLO we queried BiGG database using reaction IDs, obsolete EC numbers were merged into to the newest EC numbers available. We considered ECs found it at least one APOLLO model and filtered those that do not have any KEGG super pathway assigned to them. Each row represents a GEM, and each column represents an EC. EC numbers present in the model are coloured yellow; absent ECs are shown in grey; and EC numbers predicted by DeepECtransformer in PixiGEMs models are highlighted with red. For each EC number its super pathway is coloured annotated at the top. For each GEM its *Treponema* species and tool are coloured annotated at the left.

