## Supplemental tables and figures for "PixiGEMs – From metagenomic reads to genome scale metabolic models"

### Supplementary file with supplementary tables and figures

### SUPPLEMENTARY TABLES

| *Pipeline* | Cleaning | Host filtering | Assembly | Binning | Refinement | Abundance | GEM | Annotation | Taxonomy |
|---|---|---|---|---|---|---|---|---|---|
| *PixiGEMs* | BBDuK | bowtie2 | MEGAHIT | CONCOCT, MetaBAT2, and MaxBin2 | metaWRAP (bin_refinement) | metaWRAP | gapseq | Bakta, DeepProzyme | GTDB-tk (MAGs) and Kraken2 (clean reads) |
| *StrainMake* | fastp | bowtie2 | MEGAHIT or metaSPAdes | SemiBin2, VAMB, and/or MetaBAT2 | Binette | CheckM | CarveMe | Bakta, Prodigal, MMseqs2 | GTDB-tk (MAGs) and METEOR or MetaPhlAn4 (clean reads) |
| *metaGEM* | fastp | NA | MEGAHIT | CONCOCT, MetaBAT2, and MaxBin2 | metaWRAP (bin_refinement and reassemble_bins) | bwa and SAMtools | CarveMe, MEMOTE, SMETANA | Prokka | GTDB-tk |
| *Metagenomics-toolkit* | fastp | NA | MEGAHIT or metaSPAdes | MetaBAT2 or Metabinner or MetaCoAG | MAGsCOT. Dereplication step with Pyani and SANS | bwa | CarveMe, MEMOTE, SMETANA | Prokka, MMseqs2, RGI | GTDB-tk |
| *Maghini et al. (2025)* | HTStream-Super-Deduper, TrimGalore | bwa | MEGAHIT | CONCOCT, MetaBAT2, and MaxBin2 | DASTool, CheckM, dRep | mOTUs | NA | Prodigal, MMseqs | GTDB-tk (MAGs), mOTUs (clean reads) |

**Supplementary Table 1.** Comparison of tools used by different metagenomic pipelines and the tools used in Maghini et al. (2025). If the step is absent in the pipeline, a NA was added.

| *Pipeline* | Install | Env Size (GB) | Workflow |
|---|---|---|---|
| *PixiGEMs* | 1 pixi workspace | 12 | Snakemake |
| *StrainMake* | 36 conda envs. | 26 | Snakemake |
| *metaGEM* | 2 conda envs. and 3 PyPI programs | 3.1 | Snakemake |

**Supplementary Table 2.** Comparison of metagenomic pipelines capable of GEM reconstruction in terms of tools used for installation, installation size (not considering databases), and tools used to manage the workflow of the different pipelines.

| *Pipeline* | Cleaning | Host filtering | Assembly | Binning | Refinement | Abundance | GEM | Annotation | Taxonomy |
|---|---|---|---|---|---|---|---|---|---|
| *PixiGEMs (default submission, parallel computing nodes with 192 threads each)* | BBDuK [0:00:51] | bowtie2 [0:01:22] | MEGAHIT [0:33:35] | CONCOCT [0:26:25], MetaBAT2 [0:00:43], and MaxBin2 [00:05:54] | metaWRAP’s bin_refinement [0:49:13] | metaWRAP [0:18:45] | gapseq [0:13:04] | Bakta [0:13:30], DeepProzyme [0:00:30] | GTDB-tk [0:00:53] and Kraken2 [0:04:24] |
| *PixiGEMs (sbatch submission, 191 threads)* | BBDuK [0:01:01] | Bowtie2 [0:01:30] | MEGAHIT [0:32:52] | CONCOCT [00:22:53], MetaBAT2[0:00:43], and MaxBin2[0:05:56] | metaWRAP’s bin_refinement [0:51:40] | MetaWRAP [0:18:30] | gapseq [1:11:04] | Bakta [1:11:23], DeepProzyme [0:08:58] | GTDB-tk [0:01:02] and Kraken2 [0:03:14] |

| | | | | | | | | | |
|---|---|---|---|---|---|---|---|---|---|
| *PixiGEMs (sbatch submission, 63 threads)* | BBDuK [0:00:52] | Bowtie2 [0:00:59] | MEGAHIT [0:29:14] | CONCOCT [00:15:52], MetaBAT2 [0:00:43], and MaxBin2 [0:06:36] | metaWRAP’s bin_refinement [0:51:19] | MetaWRAP [0:09:54] | gapseq [0:36:11] | Bakta [0:34:09], DeepProzyme [0:03:08] | GTDB-tk [0:02:53] and Kraken2 [0:03:23] |
| *StrainMake* | Fastp [0:01:30] | Bowtie2 [0:13:49] | MEGAHIT [1:18:19] | SemiBin2 [0:12:07], VAMB [0:30:06], and MetaBAT2 [0:01:03] | Binette [0:08:17] | CheckM2 [0:17:39] | CarveMe [0:50:37] | Bakta [3:57:31], Prodigal [0:26:37], MMseqs2 [0:30:17] | GTDB-tk [1:16:44] |

**Supplementary Table 3.** Performance (wall-clock time in hours:minutes:seconds) of the different pipelines for each step. Each column represents a step in the metagenomic processing, while each row represents a metagenomic pipeline. If the step required more than one tool, all tools are listed and comma separated with their respective times indicated. For steps involving MAGs (GEM, and Annotation), the time for the MAG that took the longest time to run is shown. In the Taxonomy step, MAGs were classified with GTDB-tk; while, cleaned reads were classified with Kraken2. The sample with the most reads (SRR31227256) was considered for this benchmark. Three different modes to run PixiGEMs are shown: default submission, in which each step is submitted in parallel to the SLURM queueing system and run individually in a computing node with 192 threads; submitting to a single computing node with sbatch and running all steps with 191 threads (i.e., there is no parallelization); and submitting to a single computing node with sbatch and running all steps with 63 threads (i.e., this allows parallelization of up to 3 jobs, but with reduced number of threads).

**Supplementary Table 4.** Supplementary_table4.xlsx file with all EC numbers used for Supplementary figure 6.

### SUPPLEMENTARY FIGURES

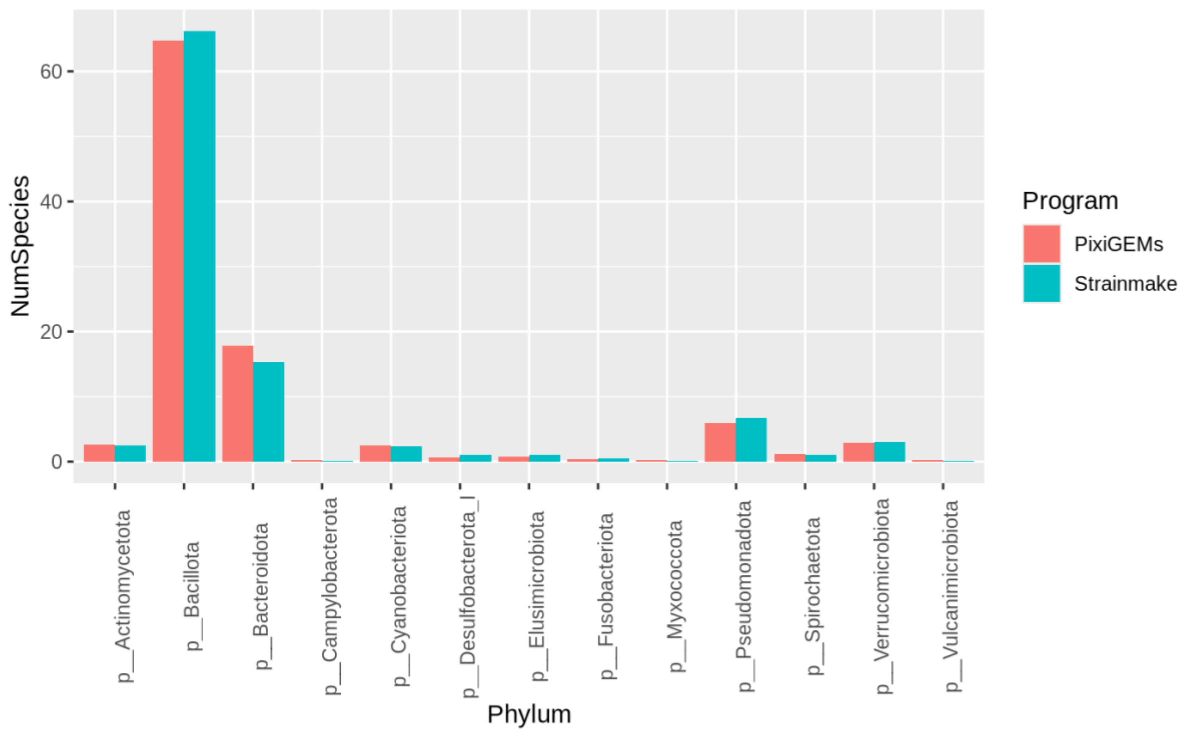


**Supplementary Figure 1.** Number of unique taxa across all samples grouped by phyla identified with PixiGEMs and StrainMake.

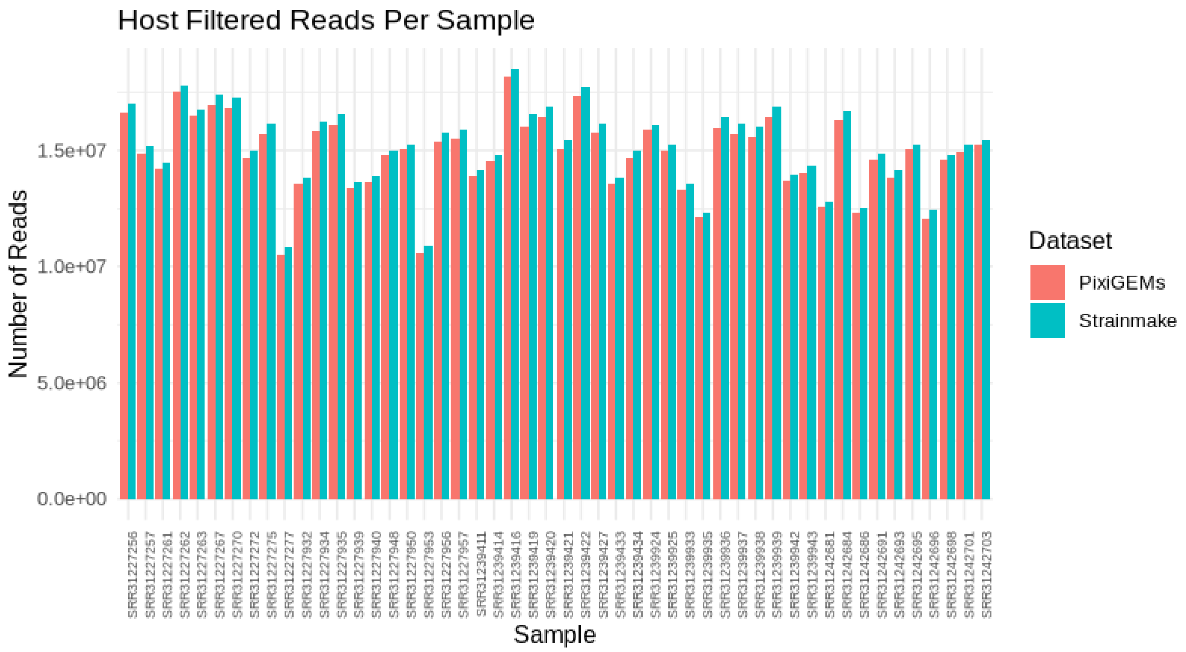



**Supplementary Figure 2.** Number of reads left after quality and host filtering for PixiGEMs and StrainMake. BBDuk is used to quality filter reads in PixiGEMs, while StrainMake uses fastp. Both pipelines use bowtie2 to filter host reads.

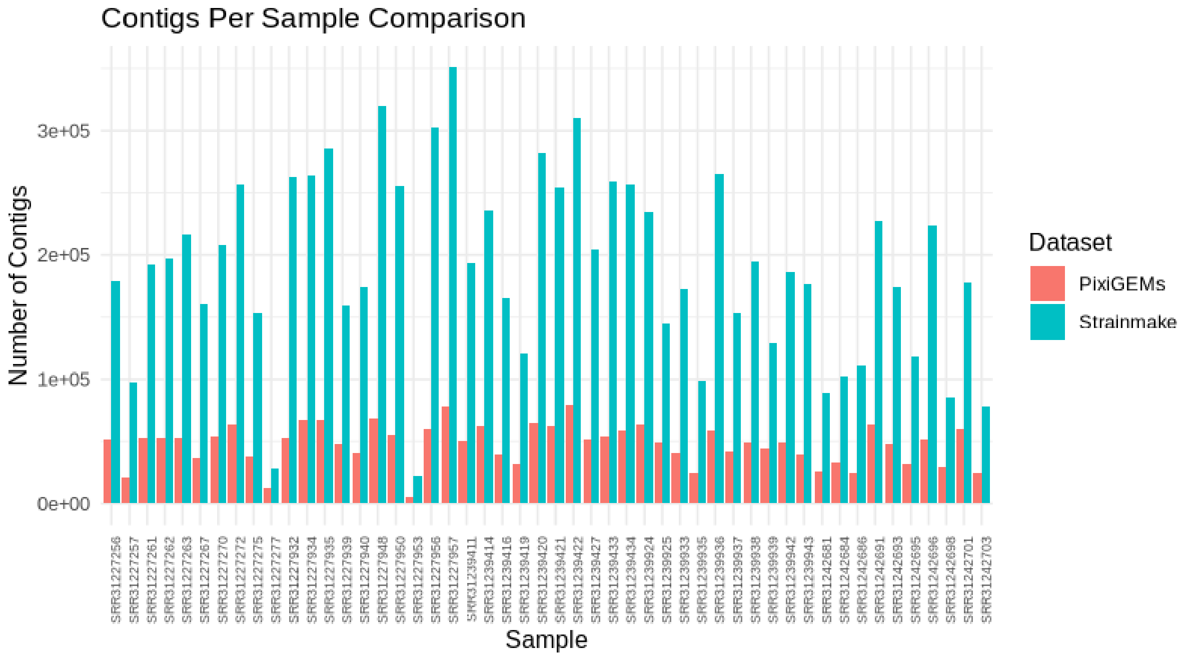



**Supplementary Figure 3.** Number of contigs per sample obtained with PixiGEMs and StrainMake after assembly with MEGAHIT. Default contig length used in PixiGEMs is 1,000 bp. StrainMake default contig length is 500 bp.

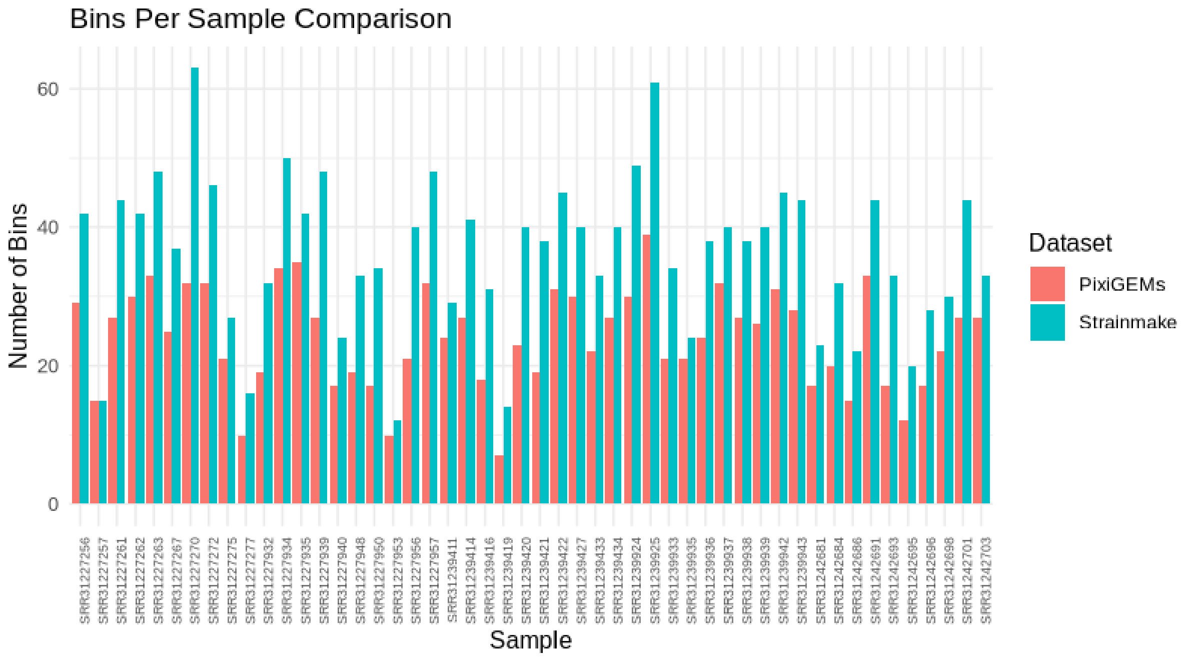


**Supplementary Figure 4**. Number of bins obtained per sample with PixiGEMs and StrainMake after bin refinement.

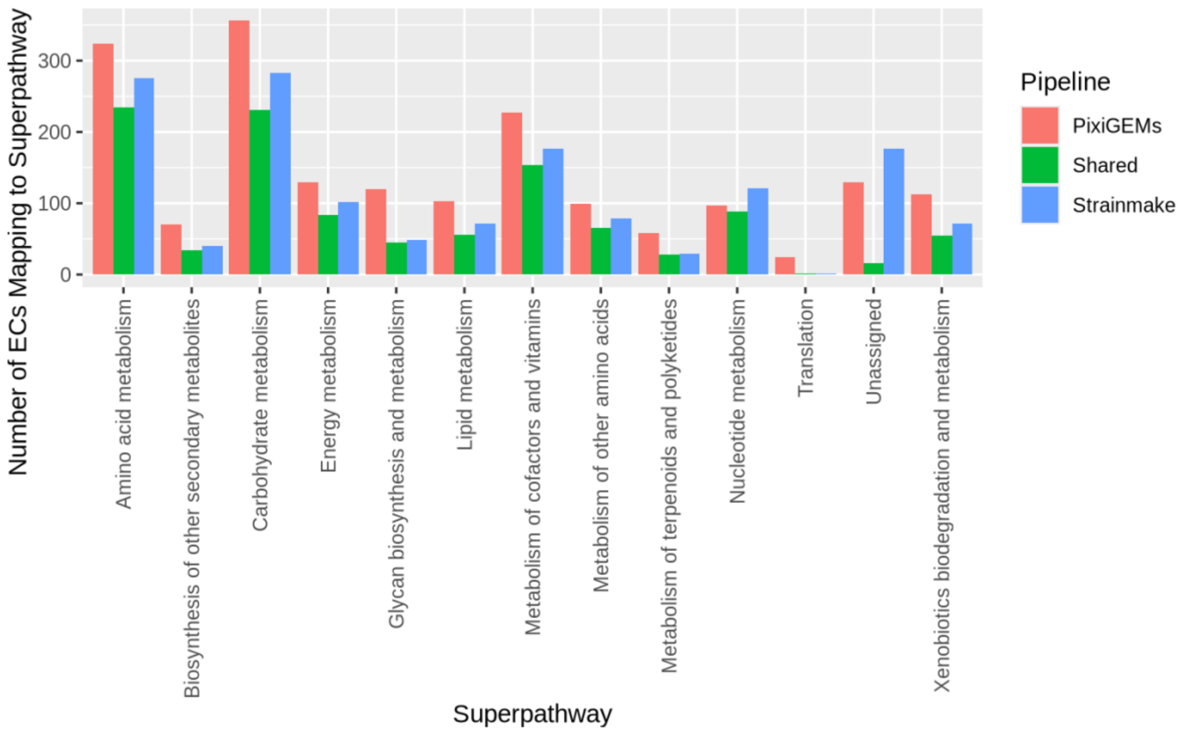


**Supplementary Figure 5.** Number of unique EC numbers across all metabolic models obtained with each pipeline and grouped by KEGG’s superpathways. EC numbers found in PixiGEMs using DeepEC are not included.

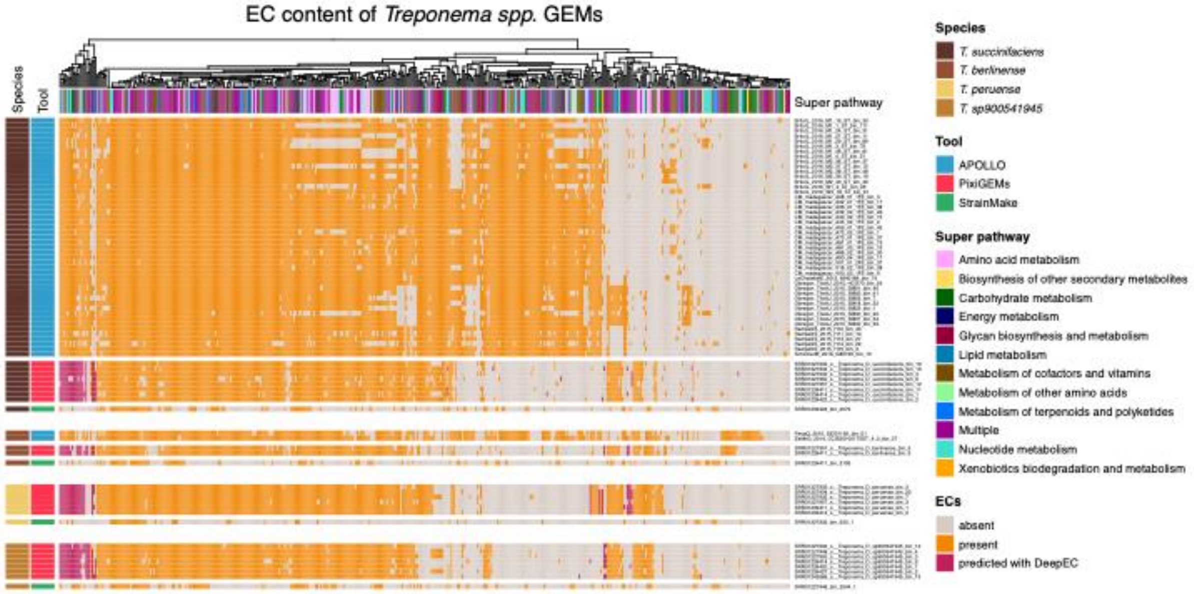


**Supplementary Figure 6.** Heatmap of ECs included in *Treponema spp.* APOLLO, PixiGEMs and StrainMake GEMs. To retrieve EC numbers from APOLLO we queried BiGG database using reaction IDs, obsolete EC numbers were merged into to the newest EC numbers available. We considered ECs found it at least one APOLLO model and filtered those that do not have any KEGG super pathway assigned to them. Each row represents a GEM, and each column represents an EC. EC numbers present in the model are coloured yellow; absent ECs are shown in grey; and EC numbers predicted by DeepECtransformer in PixiGEMs models are highlighted with red. For each EC number its super pathway is coloured annotated at the top. For each GEM its *Treponema* species and tool are coloured annotated at the left.
